# The molecular machinery of *Kudoa thunni* within Yellowfin Tuna cysts

**DOI:** 10.64898/2026.12.04.771287

**Authors:** J. Reichow, J. M. Oakley, J. A. Bolin, R. J. Harris, T. Wang, K. L. Scales, S. F. Cummins

## Abstract

*Kudoa* parasites are microscopic myxozoan organisms that can harm commercially valuable fish globally. Although several *Kudoa* species are associated with economically costly postmortem flesh degradation, the mechanisms of infection and pathology remain poorly understood. We isolated *Kudoa thunni* cysts from Australian Yellowfin Tuna (*Thunnus albacares*) and assembled a de novo transcriptome, revealing candidate effectors that may mediate host tissue degradation. We assembled a de novo *K. thunni* cyst transcriptome containing 17,635 transcripts, including genes related to cell-cycle regulation, signalling, and stress- or immune-related processes, suggesting a cyst with metabolic activity and ongoing growth and regulatory activity. Further proteomic analysis of the cysts following extraction and tandem mass spectrometry revealed cathepsin L, cathepsin D, and an ADAM-like metalloproteinase, suggesting coordinated protease activity in cyst-associated pathology. Cathepsins are prime candidates for the myoliquefaction (‘jellymeat’) effects, given their prior association in other myxozoan species. In addition, identifying calreticulin and tetraspanins at the protein level identifies candidates for host interaction. The reported molecular profiles offer a mechanistic rationale for the molecular processes involved in *K. thunni* cyst infections and underscore the urgent need for deeper genomic, proteomic, and secretory-pathway analyses. Advancing this work will be critical to developing diagnostic markers and biocontrol strategies to protect commercially important tuna stocks.

**Graphical Abstract:** 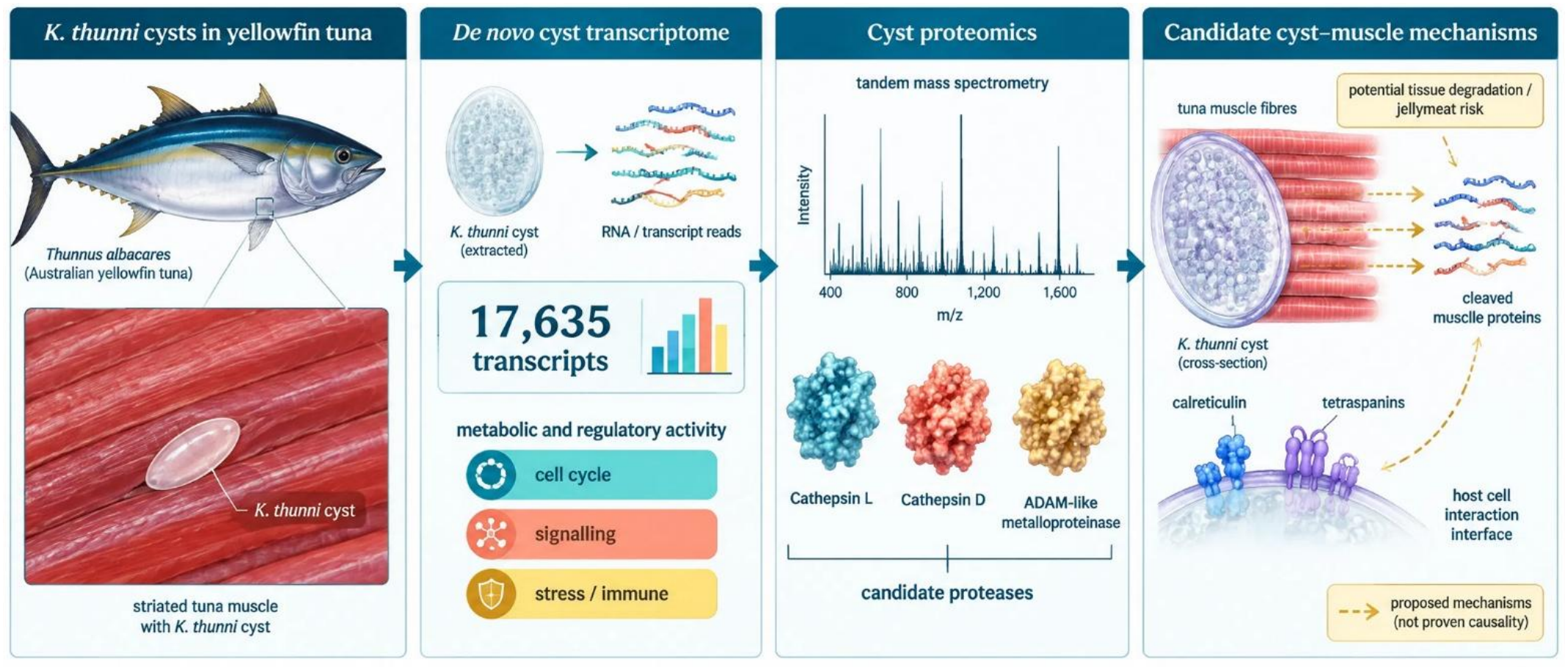

## Introduction

The cnidarian clade Endocnidozoa comprises approximately 2200 species of endoparasitic myxozoans (Atkinson, Bartholomew, & Lotan, 2018; Chang et al., 2015; Kayal et al., 2018). These endoparasites have complex life cycles that alternate between vertebrate and invertebrate hosts and infect various tissues and organs; some, such as Polypodiozoa, infect the eggs of select fish species (Holzer, Stewart, Tildesley, Wootten, & Sommerville, 2010; Kayal et al., 2018; Szczepaniak, Tomczuk, & Studzińska, 2011). They occur globally in freshwater and marine environments across all continents, including Antarctica (Ishimaru, Matsuura, Tsunemoto, & Shirakashi, 2014; Shamsi & Barton, 2024; Velasco et al., 2019; Kovaleva, Rodjuk, & Grudnev, 2002). The myxozoan genus *Kudoa* (Meglitsch, 1947), family Kudoidae, represents a growing economic threat to fish markets worldwide (Alama-Bermejo & Holzer, 2021; Trujillo-González, Allas, Miller, Becker, & Hutson, 2022).

*Kudoa* species are histozoic, usually sporulating within the skeletal muscle tissue of fish, with some species infecting various tissues (e.g., heart, brain, kidneys, gills, intestines or ovaries) of the fish host, but generally do not exhibit pathogenicity (Giulietti et al., 2020; Shamsi & Barton, 2024). Several *Kudoa* species have been observed to induce post-mortem myoliquefaction, or “jellymeat”, and cysts that may form in various fish tissues (Eiras, Saraiva, & Cruz, 2014). These features considerably reduce fillet quality and, therefore, market value, damaging the economic viability of the fishery. Furthermore, ingestion of certain species of *Kudoa*-infected fish has been reported to induce rare adverse physiological responses in humans, including nausea, vomiting and diarrhoea (Tachibana & Watari, 2020; Takashima, Suda, Oishi, & Matsushita, 2021). Recent years have seen increasingly sophisticated morphological and molecular characterisations of several *Kudoa* species. These studies have primarily focused on phylogenetic analyses to identify which *Kudoa* species have the highest homology.

Postmortem myoliquefaction is thought to result from cathepsin L protease, a proteolytic enzyme secreted by some *Kudoa* parasites, particularly *Kudoa thyrsites* (Banu & Rathinam, 2023; Henning, Hoffman, & Manley, 2013). This enzyme breaks down the fish tissues, resulting in a mushy texture, hence the coined term ‘jellymeat’, and significantly reduces the value of affected fish. Because this condition is most apparent after the fish is killed, fishermen and distributors find it especially difficult to assess fish quality before preparing it for sale to consumers (Banu & Rathinam, 2023). Tissue degradation is thought to begin while the fish is alive and worsens postmortem. To support and complete parasite development within the fish host through nutrient absorption, pre-sporogenic plasmodia (microscopic pseudocysts) release pro-enzymes that degrade the tissue immediately surrounding the infection site. While the fish is alive, muscle fibres not directly in contact with infectious plasmodia remain unaffected until after death; then the pro-enzyme release continues and myoliquefaction occurs.

Economically valuable fish species infected by *Kudoa* sp. include Atlantic salmon (*Salmo salar*), Atlantic mackerel (*Scomber scombrus*), and olive flounder (*Paralichthys olivaceus*). Infections in some species are more common in summer months, possibly because of fish migration patterns and increasingly hospitable temperatures, suggesting that climate change may potentially expand the distribution and frequency of *Kudoa* infections (Jones & Long, 2022). This necessitates innovations to mitigate *Kudoa*-related damage, including pre-mortem identification, myoliquefaction prevention, and control strategies in fish farming. One such species is *Kudoa thunni*, first described by Matsukane, Sato, Tanaka, Kamata, and Sugita-Konishi (2011), which is known to infect Albacore Tuna (*Thunnus alalunga*), Blackfin Tuna (*Thunnus atlanticus*) and Yellowfin Tuna (*Thunnus albacares*), and has been identified in Japan, Vietnam, the Caribbean islands, and eastern Australia (Bolin et al., 2021; Eiras et al., 2014; Griffin, Quiniou, Ware, Bogdanovic, & Soto, 2014; Hoai, Nhinh, Giang, Senapin, & Dong, 2022; Huda et al., 2026; Matsukane et al., 2011). *K. thunni* is known to form microscopic plasmodia, or pseudocysts, within myofibers and macroscopic white cysts within the fibrous tissue (Griffin et al., 2014). The macroscopic white cysts are believed to result from large numbers of plasmodia grouping together and reduce the commercial value of the tuna due to their unpleasant appearance (Bolin et al., 2021; Griffin et al., 2014; Shamsi & Barton, 2024). Cysts comprise a host-generated wall that encapsulates the parasites’ dormant mature spores, thereby providing a localised shelter to prevent further parasitic impact (Maor-Landaw, Smirnov, & Lotan, 2024). Recent histopathologic examination of *K. thunni*-infected Yellowfin Tuna showed that parasites present outside plasmodia were associated with myoliquefaction of the tissue (Huda et al., 2026).

Transcriptomic studies of non-*Kudoa* myxozoans, including *Myxobolus bejeranoi* (Maor-Landaw et al., 2023), *Thelohanellus kitauei* (Yang et al., 2014), *Sphaerospora molnari* (Hartigan, Kosakyan, Pecková, Eszterbauer, & Holzer, 2020), *Ceratonova shasta* (Alama-Bermejo, Bartošová-Sojková, Atkinson, Holzer, & Bartholomew, 2022), and *Tetracapsuloides bryosalmonae* (Ahmad et al., 2021), have identified key molecular components for host invasion through to sporulation. In particular, the research highlighted components associated with parasite defence, immune evasion, signalling, and migration, supported by a proteolytic arsenal. To address this knowledge gap for *Kudoa*, we used transcriptomic and proteomic approaches to identify the molecular components critical for *K. thunni* cysts in Yellowfin Tuna.

## Materials and Methods

### Animal sampling and parasite collection

A loin of Yellowfin Tuna (*T. albacares*) exhibiting small, creamy-white cysts throughout the musculature was sampled from a seafood processing facility in Mooloolaba, Australia, in October 2019. The fish was caught during routine commercial longline fishing operations within Australia’s Eastern Tuna and Billfish Fishery in the Coral Sea. After unloading in port between 3–10 days post-capture, the fish was sampled during routine processing and transferred on ice to the University of the Sunshine Coast (UniSC) research laboratory, where it was kept at -4°C for ∼24 h before dissection. The loin was heavily infected, with ∼1 cyst/g of tissue. Prior microscopic, histological, molecular, and phylogenetic examination of the same cysts by Bolin et al. (2021) had characterised the causal agent as *K. thunni* (MW492581). Twenty further cysts were isolated from the same loin, then immediately frozen at -80°C for subsequent RNA and proteomic analysis.

### RNA isolation and sequencing

Total RNA was extracted from approximately 50 mg of *K. thunni* cyst tissue (∼10 combined cysts) using Trizol Reagent (Invitrogen, CA, USA), following the manufacturer’s instructions. The purity and concentration of total RNA were measured with a NanoDrop 2000 Spectrophotometer (Thermo Scientific, Thermo Fisher Scientific). RNA sequencing and the preparation of the cDNA library were performed by Novogene (Hong Kong) using a cDNA Rapid Library Preparation Kit (Roche, Mannheim, Germany) and paired-end sequencing (∼5 Gigabases), using the Illumina HiSeq 2500 sequencing platform (Illumina, San Diego, CA, USA). The RNA-seq raw data were deposited in the NCBI BioProject database.

### De novo transcriptome assembly, annotation, and gene expression

Raw reads were filtered to remove adapter contamination and low-quality sequences before downstream analyses. Reads were discarded if they contained adapter sequences, if uncertain nucleotides (N) accounted for more than 10% of either read, or if bases with a quality score below 20 comprised more than 50% of the read. Trinity was used for *de novo* transcriptome assembly (Grabherr et al., 2011), using a workflow described at http://trinityrnaseq.github.io/. To avoid contamination from host tissue RNA, we compared the transcripts with *T. albacares* genes (BioProject PRJNA504596) using BLASTn and removed those with 100% nucleotide identity. Protein predictions were then performed using TransDecoder, which was trained on the longest open reading frames (ORFs) identified in the dataset.

Seven databases were used to determine gene function, including NR, NT, Pfam, KOG/COG, Swiss-Prot, KEGG, and GO. To calculate the gene expression level, RSEM analysed the mapping results of Bowtie2, and then read counts for each gene were further converted into FPKM values.

### Protein extraction

Individual cysts collected from Yellowfin Tuna were weighed, showing an average mass of 4.6 mg. Individual cysts were suspended in 100 µl of phosphate-buffered saline (PBS), homogenised with a pestle, and centrifuged at 14,000 × g for 10 min at 4°C. Supernatant was collected into a fresh tube.

### One-dimensional sodium dodecyl sulphate-polyacrylamide gel electrophoresis (1D SDS-PAGE)

Supernatant and pellet were lyophilised, then resuspended in 100 µL of 6 M urea and 100 µL of 2× Laemmli buffer (Bio-Rad Laboratories, Hercules, CA, USA) with 5% β-mercaptoethanol. The sample was heated at 95°C for 5 min and loaded onto a preconditioned 4–15% Mini-PROTEAN®TGX™ Precast Protein Gel (Bio-Rad). The gel was run in a Mini-PROTEAN® Dodeca Cell for 60 min at 200 V. The gel was stained using Coomassie Brilliant Blue G-250 for 1 h, rinsed in water for 30 min and placed in the fridge at 4 °C overnight. The gel image was scanned at 700 nm for 40 min using an Odyssey CLx (Li-Cor) and visualised with Image Studio 4.0 (Li-Cor).

### In-gel digestion

The entire gel lanes or sections were excised into approximately 1 mm pieces using a sterile scalpel and subjected to in-gel trypsin digestion. The gel pieces were transferred to microfuge tubes and incubated in 500 µL of 50 mM NH_4_HCO_3_ for 5 min; the solution was then removed. A 500 µL volume of 50 mM NH_4_HCO_3_ in 30% acetonitrile was added to remove Coomassie stain. Pieces were incubated in a sonicating water bath for 15 min and centrifuged using pulse centrifugation before extracting the excess liquid. A 200 µL volume of acetonitrile was added to each tube to shrink the gel pieces, incubated for 15 min and spun down using pulse centrifugation before the liquid was removed. Samples were vacuum centrifuged for 10 min. Pieces were rehydrated with 50 µL of 10 mM dithiothreitol in 100 mM NH_4_HCO_3_ before being incubated at 56 °C for 1 h. Samples were spun down using pulse centrifugation after cooling to room temperature, and the excess liquid was extracted. A volume of 200 µL of acetonitrile was added to each sample, incubated for 15 min and pulse-centrifuged before the liquid was removed. A 50 µL volume of 55 mM iodoacetamide in 100 mM NH_4_HCO_3_ was added and the pieces were incubated in the dark for 45 min. The solution was removed, 100 µL of 5 mM NH_4_HCO_3_ was added and it was incubated for 10 min before being removed. The pieces were shrunk using 200 µL of acetonitrile and incubated for 15 min before pulse centrifugation. The liquid was removed, and the gel pieces were vacuum centrifuged for 10 min. A 10 µL aliquot of 10 ng/µL trypsin in 5 mM NH_4_HCO_3_ was added to each tube and incubated overnight (∼16 h) at 37°C.

The tryptic peptides were extracted from gel pieces by sonication in a water bath for 15 min after adding 20 µL of 50% acetonitrile containing 1% formic acid. The samples were spun down by pulse centrifugation, and the excess liquid was transferred into the final sample tube. The gel pieces were shrunk by 50 µL of 100% acetonitrile, and the liquid was collected into the corresponding tubes after 15 min of sonication in a water bath. The volume of the liquid in each tube was reduced to about 1 µL with SpeedVac and transferred into the final sample tube. This was reconstituted in 5 µL of 30% acetonitrile, 0.1% formic acid and stored at − 20 °C for LC-MS/MS analysis.

### Liquid chromatography-tandem mass spectrometry (LC-MS/MS)

Tryptic peptides were prepared in 200 μL of 0.5% formic acid in Milli-Q water, and analysed by liquid chromatography-mass spectrometry on an ExionLC liquid chromatography system (AB SCIEX, Concord, Canada) coupled to a QTOF X500R mass spectrometer (AB SCIEX, Concord, Canada) equipped with an electrospray ion source. Aliquots of 20 µL of each sample were injected onto a 100 mm × 1.7 μm Aeris PEPTIDE XB-C18 100 uHPLC column (Phenomenex, Sydney, Australia) equipped with a Security Guard column for mass spectrometry analysis. For peptide elution, we used linear gradients of 5–35% solvent B over 10 min at 400 µL/min flow rate, followed by 35% to 80% solvent B in 2 min and 80% to 95% solvent B in 1 min. Solvents A and B consisted of 0.1% formic acid and 100% acetonitrile/0.1% formic acid, respectively. Solvent B remained at 95% for 1 min to wash the column, then returned to 5% solvent B for equilibration before the next sample injection. The ion spray voltage was set to 5500 V, declustering potential (DP) to 100 V, curtain gas flow to 30, ion source gas 1 to 40, ion source gas 2 to 50, and spray temperature to 450 °C. The mass spectrometer acquired mass spectral data in an information-dependent acquisition mode. Full scan TOF-MS data were acquired over the mass range 350–1400 and for product ion tandem mass spectrometry 50– 1800. Ions observed in the TOF-MS scan exceeding a threshold of 100 counts per second and a charge state of +2 to +5 were set to trigger the acquisition of product ions. The data were acquired and processed using SCIEX OS software (AB SCIEX, Concord, Canada).

### Proteomic analysis

LC-MS/MS data were imported into PEAKS Studio (Bioinformatics Solutions Inc., Waterloo, ON, Canada, version 7.0) with the assistance of the MSConvert module of ProteoWizard (3.0.1) (Chambers et al., 2012). For this study, we analysed the proteomic data against a de novo assembled, transcriptome-derived protein database to identify *Kudoa*-specific proteins. De novo sequencing of peptides, database searches, and characterisation of specific PTMs (post-translational modifications) were used to analyse the raw data; false discovery rate (FDR) was set to ≤ 1%, and [-10×log(P)] was calculated accordingly, where P was the probability that an observed match was a random event. PEAKS used the following parameters: (i) precursor ion mass tolerance, 20 ppm; (ii) fragment ion mass tolerance, 0.1 Da (the error tolerance); (iii) tryptic enzyme specificity with two missed cleavages allowed; (iv) monoisotopic precursor mass and fragment ion mass; (v) a fixed modification of cysteine carbamidomethylation; and (vi) variable modifications including lysine acetylation, deamidation on asparagine and glutamine, oxidation of methionine and conversion of glutamic acid and glutamine to pyroglutamate.

### Prediction of secreted proteins, gene ontology and KEGG pathway analysis

Identified proteins were subjected to BLASTp using non-redundant protein sequences of NCBI. BLAST results were combined and imported into BLAST2GO (Conesa et al., 2005) (version 5.1) to perform Gene Ontology (GO) and KEGG pathway analyses. Fisher’s exact test was carried out to evaluate the enrichment of GO terms in proteins with reference to the entire proteome of *K. thunni* (Ackermann & Strimmer, 2009). The significant GO terms with P < 0.01 were considered over-represented, and FDRs were calculated from P-values using the Benjamini-Hochberg procedure (Benjamini & Hochberg, 1995). Protein N-terminal signal peptide sequences were predicted using SignalP 5.0 (Almagro Armenteros et al., 2019), with the transmembrane domains predicted by TMHMM (Krogh, Larsson, von Heijne, & Sonnhammer, 2001). Here, we designated a protein as secreted only when it met SignalP criteria for containing an N-terminal signal peptide and lacked a transmembrane domain predicted by TMHMM.

## Results

### Reference transcriptome assembly and gene ontology

*Kudoa thunni* cysts were isolated from *T. albacares* flesh (**Fig. 1A**) and RNA was isolated. After Illumina RNA-seq, we obtained 11,782,104 high-quality paired reads from 12,110,826 raw reads. These were de novo assembled into a *K. thunni* cyst reference transcriptome consisting of 17,635 transcripts with a mean length of 1,715 nucleotides and 31.91% GC content. A total of 56.62% of transcripts were annotated in at least one database; 77.8% of transcripts did not display any high-confidence (E-value < 0.05) homology with any other species. Species most commonly matched included *Hydra vulgaris* (7.5%), *Thelohanellus kitauei* (5.5%), *Exaiptasia pallida* (3.3%), *Stylophora pistillata* (3.3%) and *Orbicella faveolata* (2.7%). To ensure *Kudoa*-specific transcripts, we removed transcripts with 100% nucleotide identity to *T. albacares* from subsequent analyses, leaving 16,268 confident *Kudoa*-specific transcripts (**File S1**). Most removed transcripts had low gene expression values (FPKM<2). We also identified three keratin-like transcripts; keratin contributes to myxozoan cyst structural rigidity (Maor-Landaw, Smirnov, & Lotan, 2024). The highest matched BLAST descriptions for those transcripts with similarity to known genes reflected an abundance of terms associated with factor, kinase, mitochondrial, transporter and helicase ( **Fig. 1B**). Following gene ontology analysis, the most annotated molecular functions were catalytic activity (1482 genes) and binding (1764 genes) (**Fig. 1C** and **File S3**). The most common cellular components were cell (450 genes) and organelle (374 genes), and the most common biological processes were metabolic process (1442 genes) and cellular process (1384 genes).

**Figure 1.**
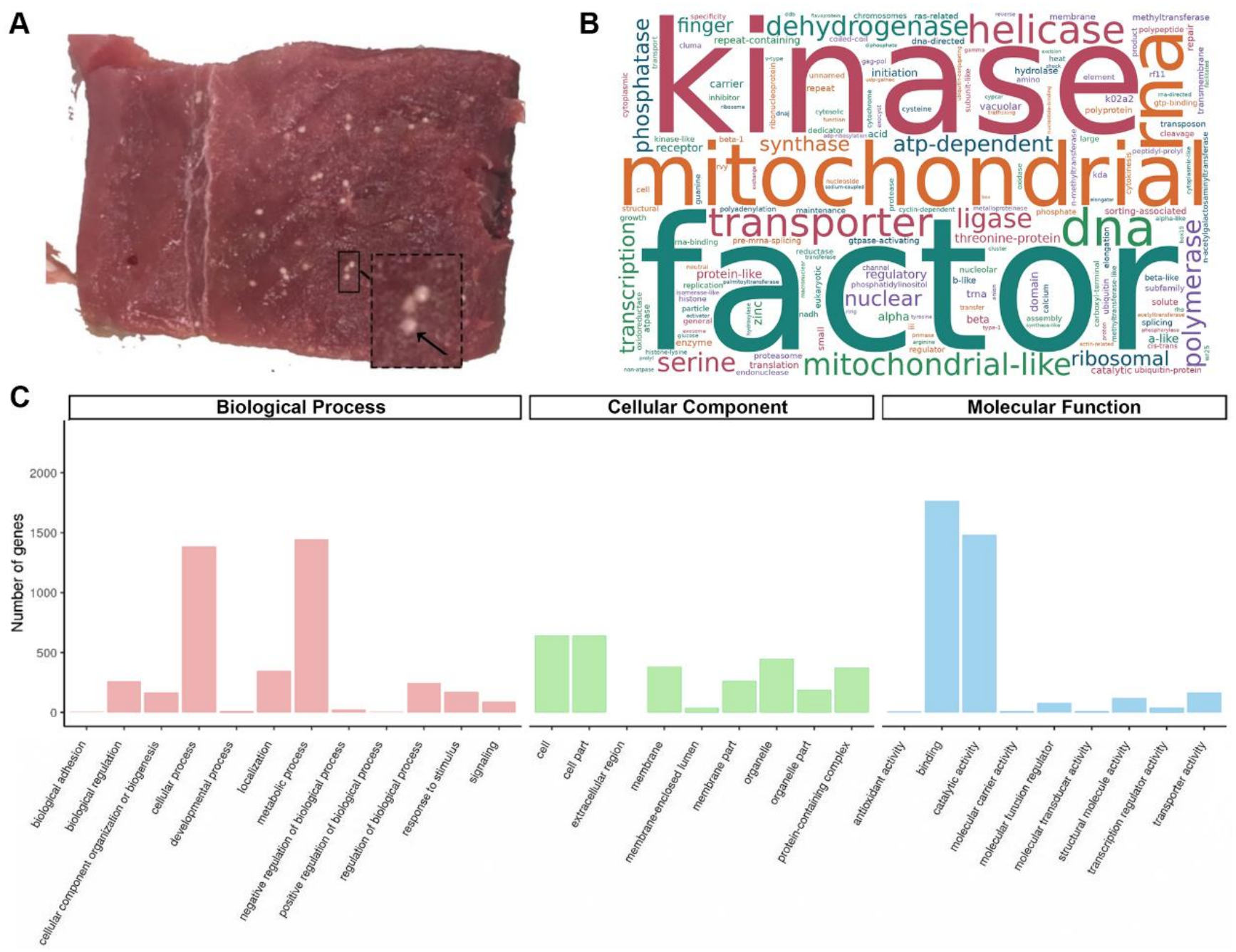
Overview of collection and transcriptomics of *Kudoa thunni* cysts. (**A**) A fresh loin of *Thunnus albacares* with boxed region digitally magnified to show three cysts. The arrow shows a single cyst. (**B**) Word cloud showing the relative abundance of annotation terms derived from gene BLAST best match. (**C**) Graph showing gene ontology for representative transcripts within Biological Process, Cellular Component and Molecular Function.

We deduced approximately 8859 transcriptome-derived proteins and performed a targeted investigation based on prior non-*Kudoa* myxozoan transcriptomics (**Table 1**). We report the presence of numerous protease transcripts, including those that encode four cathepsin L and a cathepsin D. While the cathepsin D was predicted to contain an N-terminal signal peptide that is required for protein secretion via the canonical secretion pathway, none of the cathepsin L proteins had a predicted signal peptide; however, prior research has indicated that myxozoan cathepsin L lacks a signal peptide (Funk et al., 2008), suggesting secretion via a non-canonical pathway. A multiple protein sequence alignment of *K. thunni* cathepsin L proteins shows conservation of key residues, with domains characteristic of cathepsin L, including the cathepsin propeptide inhibitor and papain family cysteine protease domains (**Fig. 2**). A single calreticulin was identified showing relatively high gene expression, while several genes were found with identity to gene silencing by microRNA (miRNA) and PIWI-interacting RNA (piRNA) metabolic processes (i.e. serrate RNA effector molecule, piwi). Relevant to nematocyst formation, our *K. thunni* cyst transcriptome supported the presence of minicollagens and nematogalectins, and we identified numerous tetraspanin transcripts related to extracellular vesicle function.

**Figure 2.**
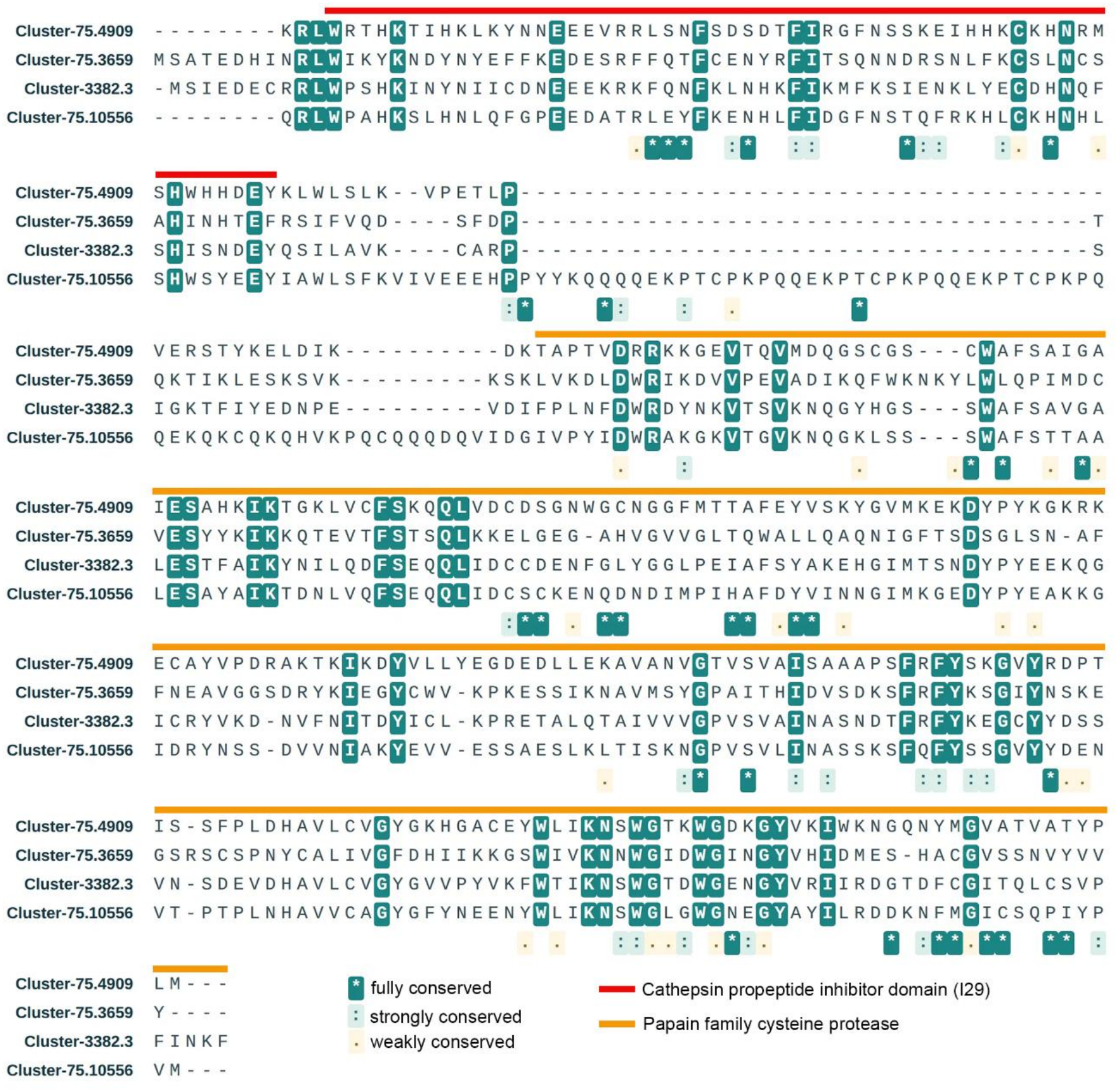
Multiple protein sequence alignment of identified deduced cathepsin L in *Kudoa thunni* cyst transcriptome.

**Table 1.** Summary of *Kudoa thunni* cyst genes encoding proteins related to protease, miRNA processing, host-parasite interaction and nematocyst formation. FPKM represents gene expression. An asterisk indicates that the corresponding protein was also identified by proteomics.

| **Gene ID** | **Gene expression (FPKM)** | **Description** |
|---|---|---|
| **Protease** |  |  |
| Cluster-75.4909 | 831.14 | Cathepsin L |
| Cluster-75.3659 | 158.01 | Cathepsin L |
| Cluster-3382.3 | 15.62 | Cathepsin L |
| Cluster-75.10556* | 14.55 | Cathepsin L |
| Cluster-3382.2 | 1.17 | Cathepsin L |
| Cluster-75.3499* | 157.17 | Cathepsin D |
| **miRNA processing** |  |  |
| Cluster-75.4384 | 164.59 | Serrate RNA effector molecule |
| Cluster-75.3248 | 97.05 | Piwi 2 |
| Cluster-75.3247 | 54.94 | Piwi 2 |
| Cluster-75.6571 | 203.44 | Piwi |
| **Host-parasite interaction** |  |  |
| Cluster-75.5168* | 728.78 | Calreticulin |
| Cluster-75.5612* | 2502.56 | Tetraspanin-7-like |
| Cluster-75.5549* | 2376.15 | Tetraspanin-4-like |
| Cluster-75.6468* | 1218.44 | Tetraspanin-7-like |
| Cluster-75.5613 | 499.7 | Tetraspanin-7-like |
| Cluster-75.1483* | 141.82 | Tetraspanin-9-like |
| Cluster-3501.1 | 5.85 | Tetraspanin-3-like |
| Cluster-3501.0 | 4 | Tetraspanin-3-like |
| Cluster-75.7369 | 0 | Tetraspanin-7-like |
| **Nematocyst formation** |  |  |
| Cluster-24.0 | 105.86 | Minicollagen |
| Cluster-75.8901 | 7.52 | Minicollagen |
| Cluster-75.6277 | 27.48 | Nematogalectin |
| Cluster-415.0 | 6.67 | Nematogalectin |

### Proteomic analysis of K. thunni cysts

Proteins from *K. thunni* cysts were separated by molecular weight (high to low), then lanes were excised for LC-MS/MS analysis and protein identification; the supernatant was divided into high (S1), medium (S2), and low (S3) molecular weight fractions for analysis (**Fig. 3A**). A combined total of 379 different proteins were identified across the pellet and supernatant fractions; 229 were detected exclusively in the pellet, 68 exclusively in the supernatant, and 82 proteins were identified in both (**Fig. 3B; File S4**). Of the 379 proteins identified, the majority were categorised into other (unknown), then enzymes, mitochondria-related, secreted, and hypothetical (**Fig. 3C**).

**Figure 3.**
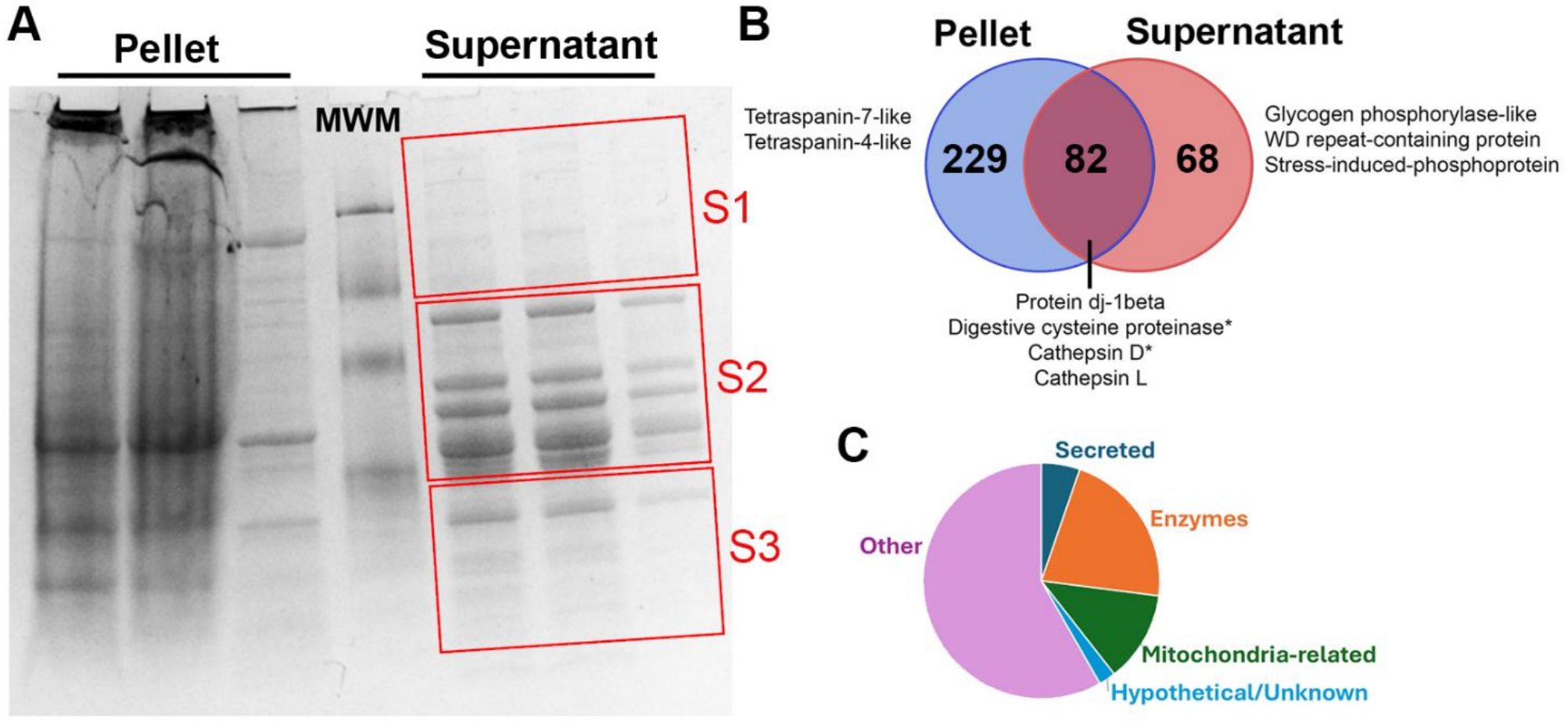
SDS-PAGE with Coomassie stain and mass spectrometry identification of *Kudoa thunni* cyst proteins. (**A**) SDS-PAGE with Coomassie stain showing isolated proteins from the pellet and supernatant preparations; each preparation was run in triplicate. Molecular weight marker (MWM), molecular weight 250 kDa ladder. (**B**) Venn diagram showing the number of unique and shared proteins identified from cyst fractions. (**C**) Pie graph showing the categories of proteins identified.

Our proteomics confirmed the presence of proteases (e.g. cathepsins), host-parasite interaction proteins (e.g. calreticulin) and extracellular vesicle-associated proteins (e.g. tetraspanins). The seven putative secreted proteins were calreticulin, disintegrin and metalloproteinase domain-containing protein 2, endoplasmic reticulum chaperone BiP, cathepsin D, papilin, protein disulfide-isomerase domain protein and protein disulfide-isomerase A3 (**Fig. 4 and Table 2**). In addition, our proteomics identified a cathepsin L. Four of the secretory proteins (calreticulin, BiP, protein disulfide-isomerase domain protein and protein disulfide-isomerase A3) are known to be associated with protein folding and quality control within secretory pathways (i.e. oxidative protein folding, molecular chaperone activity and protein quality control within the endoplasmic reticulum). These were among the most highly expressed genes. Papilin exhibited a highly cysteine-rich multidomain architecture consistent with an extracellular matrix-associated glycoprotein involved in structural organisation and protein–protein interactions.

**Figure 4.**
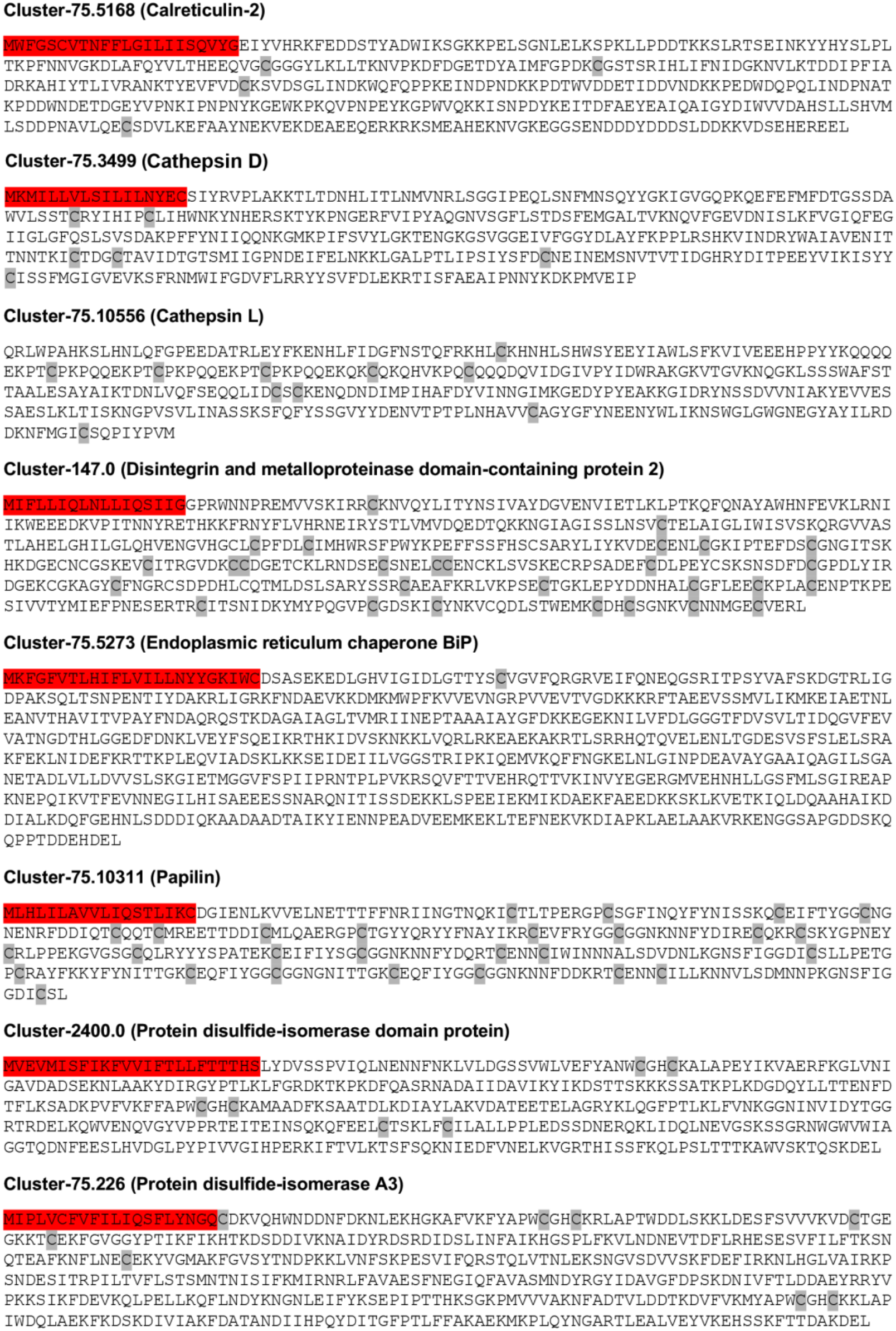
Amino acid sequences of seven predicted secreted proteins and cathepsin L identified by proteomic analysis of *Kudoa thunni* cysts. Red, predicted signal peptide; grey, cysteine.

**Table 2.**
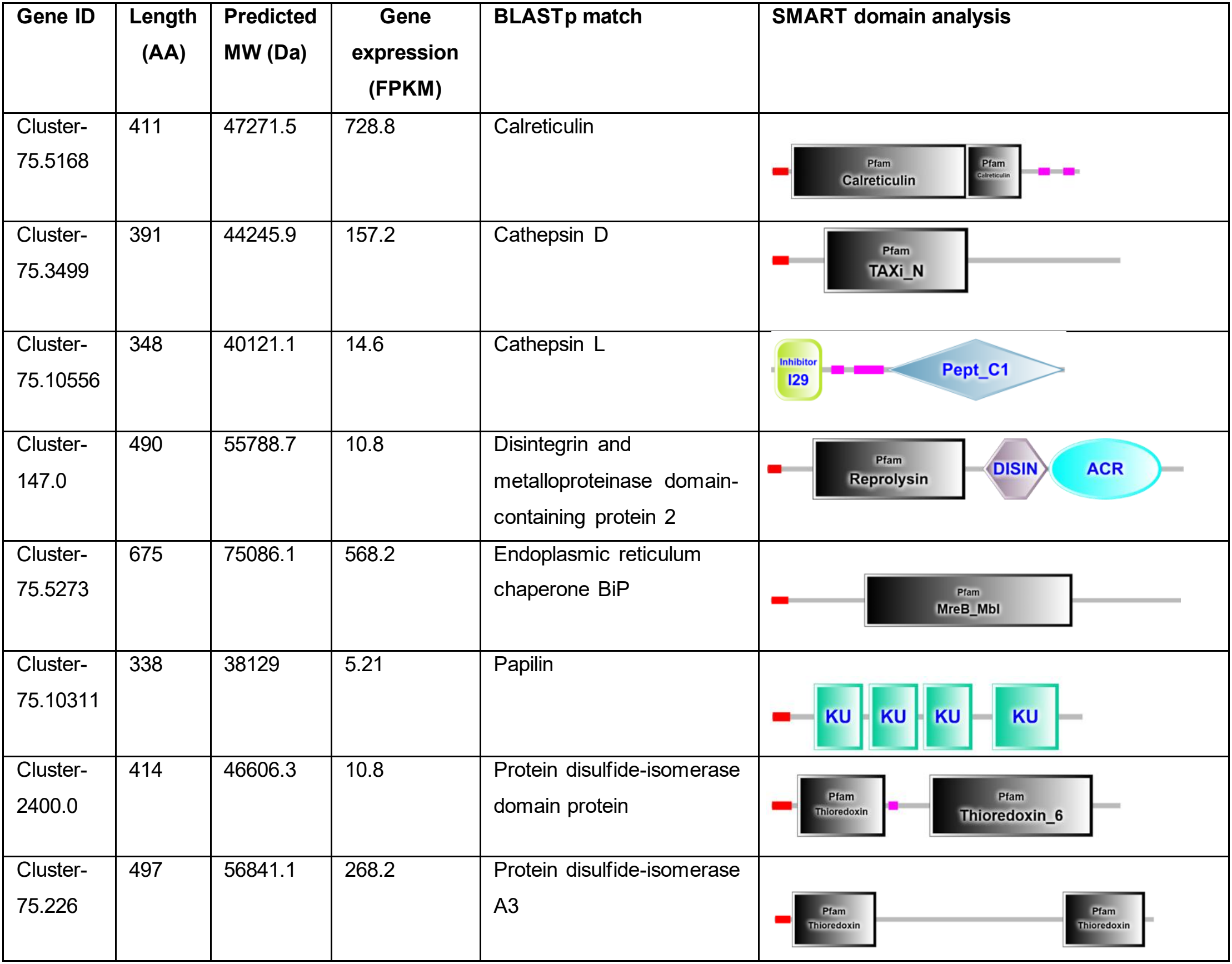
Characteristics and SMART domain architecture of seven predicted secreted proteins and cathepsin L identified in *Kudoa thunni*. Conserved domains predicted by SMART are shown schematically.

## Discussion

*Kudoa* parasites are an emerging problem in wild-capture fisheries and may become a major issue for aquaculture. Our understanding of the molecular processes that facilitate *Kudoa* host infection, proliferation, and progression throughout its life cycle is sparse, which limits our ability to mitigate its impacts. This study investigated *Kudoa thunni* that had infected a Yellowfin Tuna to better understand its molecular toolkit at the cyst stage. We report insights that detail the genes expressed and proteins present within a *Kudoa* cyst.

A de novo assembled *K. thunni* cyst transcriptome revealed 17,635 transcripts, including many coding for survival and maintenance in the protected, host-associated environment. Specifically, gene transcripts were associated with metabolism, protein synthesis and turnover, membrane and lipid remodelling, intracellular transport, and cellular maintenance. The expression profile also included genes linked to cell-cycle regulation, signalling, and stress or immune-related processes, suggesting metabolic activity with ongoing growth and regulatory activity. The dataset also included many transcripts annotated as hypothetical or unknown, which is typical for phyla that have not been well studied at the molecular level. Since gene expression data were derived from a single combined cyst sample, only tentative interpretation of transcript expression levels (FPKM) could be reported in this study.

Mature myxozoan spores have been described as metabolically dormant (Maor-Landaw et al., 2023), which implies that identified mRNAs may be present without immediate translation. Therefore, we investigated the proteins present within the *K. thunni* cyst. Our proteomic analysis identified 379 distinct proteins from combined insoluble (pellet) and supernatant *K. thunni* cyst preparations. Protein annotation categorised the proteins into enzymes, mitochondria-related, secreted, hypothetical/unknown and other; of those annotated, it again suggested a biologically active cyst containing proteins for cellular upkeep, nutrient processing, and possible interaction with host tissue. Further investigation of those previously identified in non-*Kudoa* myxozoans supported a role for several processes, either active or in preparation for infection. These included proteases, including cathepsin L and cathepsin D. In *Kudoa*, the cathepsin L-like cysteine protease of *K. paniformis* and *K. thyrsites* has been biochemically linked to post-mortem myoliquefaction (Funk et al., 2008; Henning et al., 2013). During live infection, cathepsins L and D might digest host proteins for nutrient acquisition or alter tissue immediately surrounding the cyst. After death, declining muscle pH and loss of host regulation could increase the activity or substrate access of acid-active proteases, potentially contributing to flesh softening. This hypothesis links measured proteins to a possible post-mortem effect without assuming that all *Kudoa* species behave identically. This is consistent with multiple cathepsin D and cathepsin L transcripts found in *M. bejeranoi*, expressed from proliferation to sporulation (Maor-Landaw et al., 2023). We predict that cathepsins are also important for *K. thunni* in degrading the host tissues and the extracellular matrix, evading the host immune response, and preventing an acute inflammatory response (Alama-Bermejo et al., 2022; Hartigan et al., 2020).

In addition to cathepsins, several proteins show features consistent with enzymatic breakdown of flesh. Together, these seven proteins support a provisional hypothesis for a *K. thunni* cyst-stage secretome. Here, “candidate secretome” refers to proteins predicted to enter the endoplasmic reticulum (ER) secretory pathway and therefore potentially be released from the cyst or displayed at its surface; the cyst-homogenate data do not demonstrate either location. Four candidates (BiP, PDI, PDIA3 and calreticulin) are ER chaperones or folding enzymes that could provide the folding capacity required to produce proteins before export. Papilin, the ADAM-like metalloproteinase and cathepsin D have features consistent with extracellular-matrix interaction, adhesion or proteolysis. In mammalian antibody-secreting cells, BiP increases as the ER expands to sustain high secretory output (Gass, Gifford, & Brewer, 2002), suggesting that BiP can indicate ER secretory capacity even if it remains intracellular. The co-detection of these folding proteins with signal-peptide-bearing, cysteine-rich and proteolytic proteins therefore provides a rational basis for testing the candidate secretome, particularly given the limited molecular information available for myxozoans (Alama-Bermejo & Holzer, 2021; Almagro Armenteros et al., 2019).

The four ER-associated proteins have clear intracellular functions. BiP stabilises nascent polypeptides, PDI and PDIA3 introduce or rearrange disulfide bonds, and calreticulin assists calcium-dependent glycoprotein folding. These activities are relevant because papilin and the ADAM-like candidate are cysteine-rich proteins whose maturation is likely to require oxidative folding. KDEL/HDEL motifs support a primary ER location for the chaperones. Evidence from other parasites nevertheless provides a separate, testable possibility that a fraction may also reach the parasite surface. In *Neospora caninum*, a PDI is also found at the parasite surface and contributes to tachyzoite-host cell interaction (Naguleswaran et al., 2005). *Trypanosoma cruzi* calreticulin, despite having an ER-retention sequence, is translocated to the parasite exterior and binds complement C1 during infection (Castillo et al., 2013). These examples do not establish the location of the *K. thunni* proteins. They justify testing whether PDI, PDIA3 or calreticulin-2 occur only in the ER or whether a smaller fraction is exposed on the cyst surface or released into the surrounding tuna tissue.

Papilin and the ADAM-like protein could act directly at the cyst-tuna muscle boundary. In *Caenorhabditis elegans*, papilin is an abundant basement-membrane component that facilitates type IV collagen removal during tissue expansion (Keeley et al., 2020). This demonstrates that papilin can participate in matrix turnover during tissue expansion. In *K. thunni*, the specific hypothesis is that papilin binds components of the tuna extracellular matrix and, through its Kunitz domain, limits protease activity near the cyst. The ADAM-like protein could provide local proteolytic activity. Mammalian ADAM9 cleaves extracellular portions of membrane proteins, and the disintegrin regions of several ADAMs bind integrins (Eto et al., 2002; Izumi et al., 1998). A *Kudoa* ADAM-like protein could therefore cleave extracellular-matrix or cell-surface substrates and could also bind adhesion receptors. Together, papilin-mediated inhibition and ADAM-like proteolysis provide a testable mechanism for restricting tissue remodelling to the immediate cyst boundary during growth.

A separate hypothesis concerns recognition of the cyst by the tuna immune system. Complement proteins, inflammatory mediators and signals from damaged muscle could stimulate responses at the cyst surface. Other parasites provide examples in which proteins normally associated with ER quality control also occur at the parasite surface: *T. cruzi* calreticulin binds complement C1, whereas surface PDI contributes to host-cell interaction in *N. caninum* (Castillo et al., 2013; Naguleswaran et al., 2005). In *K. thunni*, the corresponding tests would determine whether calreticulin binds tuna complement and whether surface-exposed PDI or PDIA3 alters disulfide bonds in parasite or host adhesion proteins. The present dataset does not demonstrate surface localisation or either function. Until localisation is measured, we interpret these proteins primarily as ER folding proteins, with possible additional roles at the cyst surface. If confirmed, those additional roles could contribute to cyst persistence within tuna muscle.

Taken together, the proposed cyst-stage model contains four specific activities (**Fig. 5**). First, BiP, PDI, PDIA3 and calreticulin fold proteins within the ER, including cysteine-rich proteins that may later be exported. Second, papilin and the ADAM-like protein may regulate adhesion and extracellular-matrix turnover at the cyst-muscle boundary. Third, if a fraction of calreticulin, PDI or PDIA3 reaches the cyst surface, those proteins may interact with tuna complement or adhesion proteins. Fourth, cathepsin D and the ADAM-like protein may cleave different host substrates, with activity potentially changing as muscle pH falls and cellular compartments break down after harvest. This model is consistent with the observation of visible *K. thunni* cysts without requiring the species to invariably produce jelly flesh. Indeed, an Australian study found *K. thunni* with cysts in Yellowfin Tuna and *K. musculoliquefaciens* with myoliquefaction in swordfish (Bolin et al., 2021). Differences among species in the abundance, location, processing or activation of comparable secretory-pathway and protease proteins may therefore help determine whether infection produces discrete cysts or progresses to post-mortem tissue breakdown.

**Figure 5.**
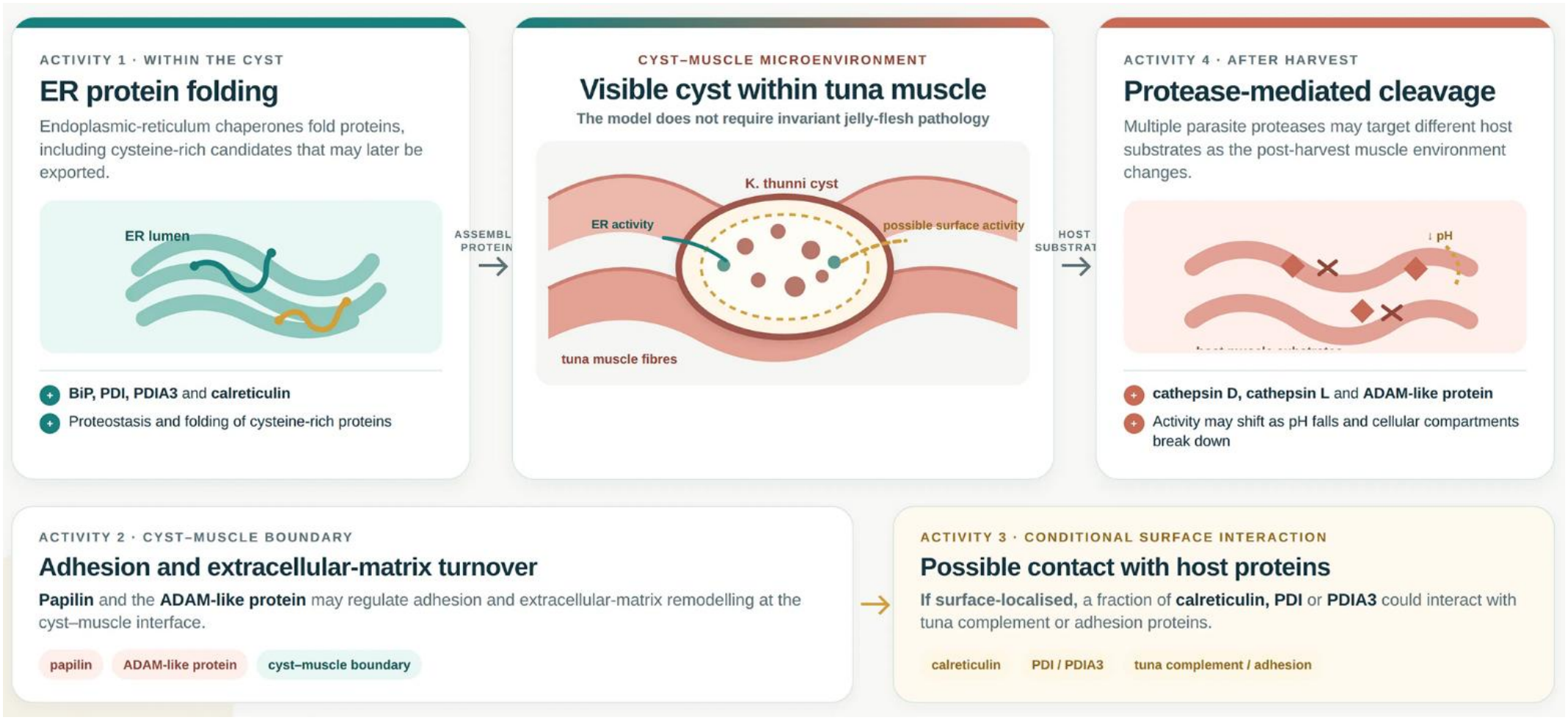
A conceptual model based on detected parasite proteins and proposed mechanisms.

Our proteomics analysis also confirms several proteins typically associated with host-parasite interactions, including extracellular vesicle-related proteins. Extracellular vesicles mediate host-parasite interactions by carrying proteases, calreticulin, and glycolytic enzymes, or by delivering miRNA-based silencing elements (Menezes & Tasca, 2024). We report transcriptomic and proteomic identification of tetraspanins associated with extracellular vesicles (Andreu & Yáñez-Mó, 2014). Extracellular vesicles derived from endoparasites act as messengers that transfer proteins, lipids, and nucleic acids, and tetraspanins help facilitate cell interactions. Their presence in the *K. thunni* cyst supports investigating a role for extracellular vesicles in host-parasite interactions, although vesicle production and function were not established here.

Yellowfin Tuna generated an estimated US$1.6 billion in landed value in the Western and Central Pacific in 2024 (Western and Central Pacific Fisheries Commission, 2025). From a fisheries management and quality control perspective, these insights open new avenues for developing predictive diagnostic assays targeting secreted proteins to screen individual fish before post-mortem damage occurs. If *K. thunni* releases these candidate proteins into host tissues or circulation, they could provide targets for enzyme-linked immunosorbent assays to detect parasite antigens in live or freshly caught fish. Furthermore, the corresponding transcript sequences could inform portable, field-ready loop-mediated isothermal amplification or quantitative PCR assays, enabling processing plants to perform rapid, non-destructive individual screening at harvest. Crucially, comparative genomics suggests a highly conserved functional blueprint across the genus *Kudoa* and other myxozoans; many of the identified components are shared with closely related species such as *K. thyrsites* and *K. septempunctata.* Identifying these overlapping secretome profiles not only broadens our fundamental understanding of myxozoan virulence factors but also accelerates the development of universal diagnostic tools to protect global finfish aquaculture and wild-capture fisheries from catastrophic product degradation.

## Acknowledgements

We thank Walker Seafoods Australia for providing fish samples and fishers’ knowledge, and Conor Fogarty for assistance with laboratory work.

## Supplementary data

**File S1.** Fasta file containing all transcripts derived from de novo assembly of *Kudoa thunni* cyst RNA.

**File S2.** Fasta file containing all proteins derived from *de novo* assembled *Kudoa thunni* cyst transcriptome.

**File S3.** Annotation of *Kudoa thunni* cyst transcriptome.

**File S4.** Mass spectrometry of *Kudoa thunni* cyst.

